# Ion diffusion and migration in dendritic spines

**DOI:** 10.64898/2026.12.24.776705

**Authors:** Fan zhang, Zhuli Zhang, Long Zhang, Hui-Xiao Duan, Haili Qin

## Abstract

Dendritic spines are key sites for synaptic enrichment, and their electrical properties play a crucial role in synaptic plasticity. However, due to their minute structure, direct measurement of physical quantities within dendritic spines is highly challenging. To study the electrical behavior of dendritic spines, researchers typically rely on Ohm’s law to analyze their electrical properties, often overlooking the influence of ion concentration diffusion. In this study, we used the Poisson-Nernst-Planck (PNP) equations to compute, at the nanoscale, the effects of ion concentration diffusion on current and potential within dendritic spines. We found that the effect of the diffusion current is related to the input impedance of the dendrite connected to the dendritic spine. As the input impedance of the dendrite increases, the effect of the diffusion current increases. When the input impedance of the dendrite is approximately 1 GΩ, the amount of charge entering the dendritic spine via the diffusion current reaches 60% of the amount of charge entering the dendritic spine through AMPA channels. In this case, studying the electrical properties of dendritic spines using Ohm’s law would be significantly affected. More importantly, diffusion current prolongs the duration of depolarization in dendritic spines. The existence of a diffusion current may provide a certain physical basis for the existence of spike-timing-dependent plasticity (STDP). Therefore, when investigating the electrical properties of dendritic spines, the diffusive effects caused by ion concentration gradients should not be neglected.

## I. INTRODUCTION

Synaptic plasticity mechanism is one of the central issues in brain and neuroscience research, crucial for understanding how intelligence emerges in the brain. In many neurons, synaptic connections are primarily concentrated on dendritic spines. Understanding the mechanisms by which chemical and electrical signals propagate through dendritic spines and their connected dendrites is fundamental to uncovering the intrinsic mechanisms of synaptic plasticity. Studies have shown that different plasticity rules exist across various compartments of dendritic spines [1]. The independence of dendritic spines in biochemical reactions has been widely supported [2]. However, within spine structures, not only numerous biochemical reactions occur but also the transmission and integration of electrical signals—more importantly, the integration and propagation of electrical signals underlie the generation of intelligent behavior [3]. To date, the degree of electrical isolation of dendritic spines remains highly controversial.

The resistance of the dendritic spine neck is an important indicator of the electrical isolation of dendritic spines, and extensive research has been conducted on the resistance of the dendritic spine neck [4–7]. Due to the minute size of dendritic spines, studying their electrical behavior presents significant challenges. Currently, two main approaches are used to measure the resistance of the spine neck: one involves measuring ion concentration diffusion within the spine [4, 5], and the other estimates the resistance using the traditional Ohm’s law [6, 7]. Due to limitations in measurement techniques and theoretical approximations, the currently reported resistance values for spine necks range between 0.1 and 1000 MΩ [2].

This study primarily investigates the impact of ionic diffusion processes on the current distribution in dendrites spin. When studying the resistance of dendritic spine necks, dendrites and spines are typically approximated as resistors, neglecting the diffusion current contributed by ion concentration gradients [6, 7]. However, in reality, when dendritic spines are stimulated, ions such as Na^+^ and K^+^ exhibit significant local accumulation at the spine head, neck, and adjacent dendritic regions [8]. This means that at the dendritic spines, diffusion due to ion concentration gradients also contributes to the current [9]. To better understand how charge accumulation affects current transmission within dendrites spin, this paper will simulate the evolution of current and ion concentrations in dendrites spin following ionic stimulation using the PNP equations. The solution of coupled PNP equations and the plotting of grids are performed using COMSOL Multiphysics v6.4. The convergence criterion for the estimated error in each time step used a relative tolerance of 0.0001.

## Methods

### PNP equations

In neurons, the primary mediators involved in chemical and electrical signal transmission are various charged ions, which form an ionic solution within the cell. The processes of current and potential changes in such ionic solutions are described by the PNP equations, as follows:

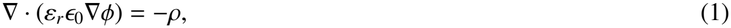

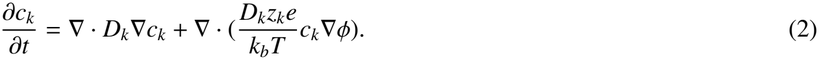

In the PNP system (1) and (2), the ion species *k* = {Na^+^,K^+^,Ca^2+^,Cl^−^}. *ϕ* is the electrical potential (in mV) and *c*_*k*_ is the concentration of ions of type *k* (in mmol/L). Furthermore, *ϵ*_*r*_ is the relative permittivity of the medium (unitless), *ϵ*_0_ is the vacuum permittivity (it fF/m), *z*_*k*_ is the valence of ion species *k* (unitless), *D*_*k*_ is the diffusion coefficient of ion species *k* (in nm^2^/ms), *e* is the elementary charge (in C), *k*_*B*_ is the Boltzmann constant (in mJ/K), and T is the temperature (in K). Moreover, *ρ* is the charge density (in C/cm^3^). In the simulation of this paper, the charge density *ρ* is represented as

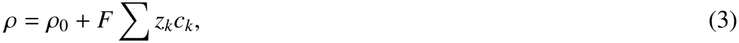

where *ρ*_0_ is the background charge density (in C/cm^3^). The background charge is primarily used to maintain the system’s electrical neutrality, with the main contribution coming from negatively charged proteins. Since the diffusion coefficient of negatively charged proteins is much smaller than that of ions such as sodium and potassium, the effect of their diffusion on charge distribution is neglected in the calculations. Therefore, in the subsequent calculations, only the diffusion processes of sodium, potassium, calcium, and chloride ions are considered. The effective diffusion constant 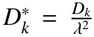 is composed of the diffusion constant *D*_*k*_ in dilute aqueous solutions and the tortuosity factor *λ*^2^. The diffusion coefficients of different ions are divided into two categories: intracellular and extracellular. For extracellular ions, we used the value *λ* = 1.6. Inside the cell, due to the presence of numerous obstacles such as proteins, cytoskeleton, and organelles, we used the value *λ* = 3.2 [10]. The corresponding values are shown in Table 1.

**TABLE I:**
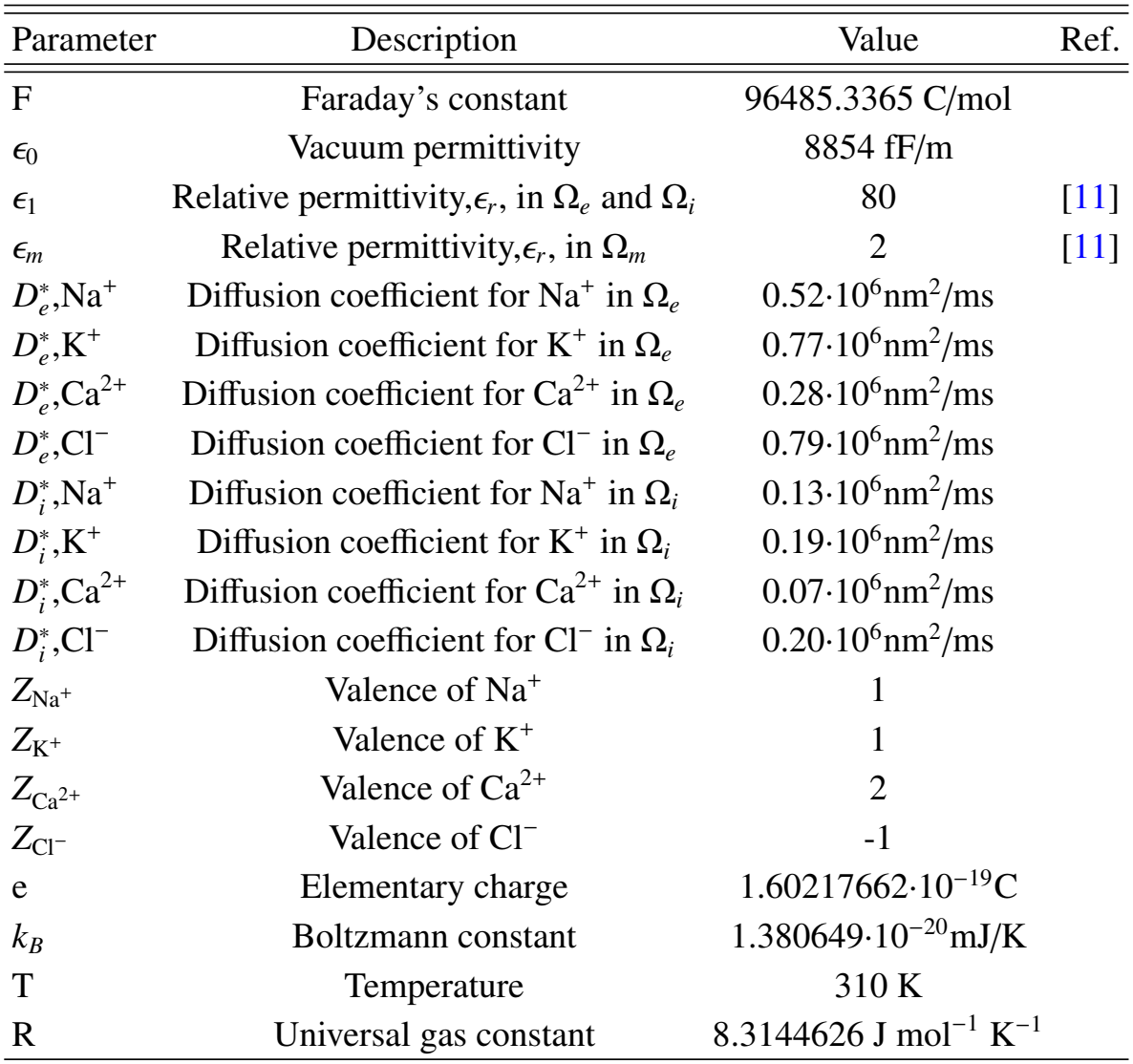
Parameter values used in the simulations.

| Parameter | Description | Value | Ref. |
|---|---|---|---|
| F | Faraday's constant | 96485.3365 C/mol |  |
| *ϵ*<sub>0</sub> | Vacuum permittivity | 8854 fF/m |  |
| *ϵ*<sub>1</sub> | Relative permittivity,*ϵ*<sub>*r*</sub>, in Ω<sub>*e*</sub> and Ω<sub>*i*</sub> | 80 | [11] |
| *ϵ*<sub>*m*</sub> | Relative permittivity,*ϵ*<sub>*r*</sub>, in Ω<sub>*m*</sub> | 2 | [11] |
| *D*<sub>*e*</sub><sup>\*</sup>,Na<sup>+</sup> | Diffusion coefficient for Na<sup>+</sup> in Ω<sub>*e*</sub> | 0.52·10<sup>6</sup>nm<sup>2</sup>/ms |  |
| *D*<sub>*e*</sub><sup>\*</sup>,K<sup>+</sup> | Diffusion coefficient for K<sup>+</sup> in Ω<sub>*e*</sub> | 0.77·10<sup>6</sup>nm<sup>2</sup>/ms |  |
| *D*<sub>*e*</sub><sup>\*</sup>,Ca<sup>2+</sup> | Diffusion coefficient for Ca<sup>2+</sup> in Ω<sub>*e*</sub> | 0.28·10<sup>6</sup>nm<sup>2</sup>/ms |  |
| *D*<sub>*e*</sub><sup>\*</sup>,Cl<sup>−</sup> | Diffusion coefficient for Cl<sup>−</sup> in Ω<sub>*e*</sub> | 0.79·10<sup>6</sup>nm<sup>2</sup>/ms |  |
| *D*<sub>*i*</sub><sup>\*</sup>,Na<sup>+</sup> | Diffusion coefficient for Na<sup>+</sup> in Ω<sub>*i*</sub> | 0.13·10<sup>6</sup>nm<sup>2</sup>/ms |  |
| *D*<sub>*i*</sub><sup>\*</sup>,K<sup>+</sup> | Diffusion coefficient for K<sup>+</sup> in Ω<sub>*i*</sub> | 0.19·10<sup>6</sup>nm<sup>2</sup>/ms |  |
| *D*<sub>*i*</sub><sup>\*</sup>,Ca<sup>2+</sup> | Diffusion coefficient for Ca<sup>2+</sup> in Ω<sub>*i*</sub> | 0.07·10<sup>6</sup>nm<sup>2</sup>/ms |  |
| *D*<sub>*i*</sub><sup>\*</sup>,Cl<sup>−</sup> | Diffusion coefficient for Cl<sup>−</sup> in Ω<sub>*i*</sub> | 0.20·10<sup>6</sup>nm<sup>2</sup>/ms |  |
| *Z*<sub>Na<sup>+</sup></sub> | Valence of Na<sup>+</sup> | 1 |  |
| *Z*<sub>K<sup>+</sup></sub> | Valence of K<sup>+</sup> | 1 |  |
| *Z*<sub>Ca<sup>2+</sup></sub> | Valence of Ca<sup>2+</sup> | 2 |  |
| *Z*<sub>Cl<sup>−</sup></sub> | Valence of Cl<sup>−</sup> | -1 |  |
| e | Elementary charge | 1.60217662·10<sup>−19</sup>C |  |
| *k*<sub>*B*</sub> | Boltzmann constant | 1.380649·10<sup>−20</sup>mJ/K |  |
| T | Temperature | 310 K |  |
| R | Universal gas constant | 8.3144626 J mol<sup>−1</sup> K<sup>−1</sup> |  |

### Geometric structure

To simulate ion concentration diffusion and migration in dendritic spines, we used a dendritic structure with rotational symmetry, as shown in Fig.1(a). In the structure shown in Fig.1(a), dendritic spine is located at one end of the dendrite rather than on the familiar side. The primary goal is to reduce computational resource consumption, as simulating nanoscale dendritic structures at full scale requires enormous computational resources. Using axially symmetric current stimulation and dendritic structures allows the three-dimensional dendrites to be approximated as two-dimensional structures for computation, thereby improving computational efficiency. The simplified two-dimensional structure is shown as the red-marked plane in Figure 1(b). In calculations, the computational domain can be divided into three parts: extracellular Ω_*e*_, cell membrane Ω_*m*_, and intracellular Ω_*i*_. Specific parameters for dendritic spines, dendrites, and cell membranes are shown in Table 2. Among these parameters, the dendritic length (*W*_*t*_) and radius parameters 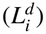 are variable. The primary goal of these two variable parameters is to simulate different dendritic environments. Because the diameters of dendrites connected to dendritic spines vary widely, the equivalent input impedance of dendrites with different diameters ranges from 1.3 GΩ to 10 MΩ [6, 12].

**TABLE II:**
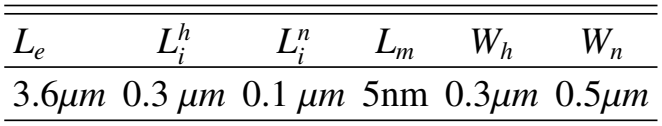
Geometric parameters of dendritic spines and dendrite simulations.

**FIG. 1:**
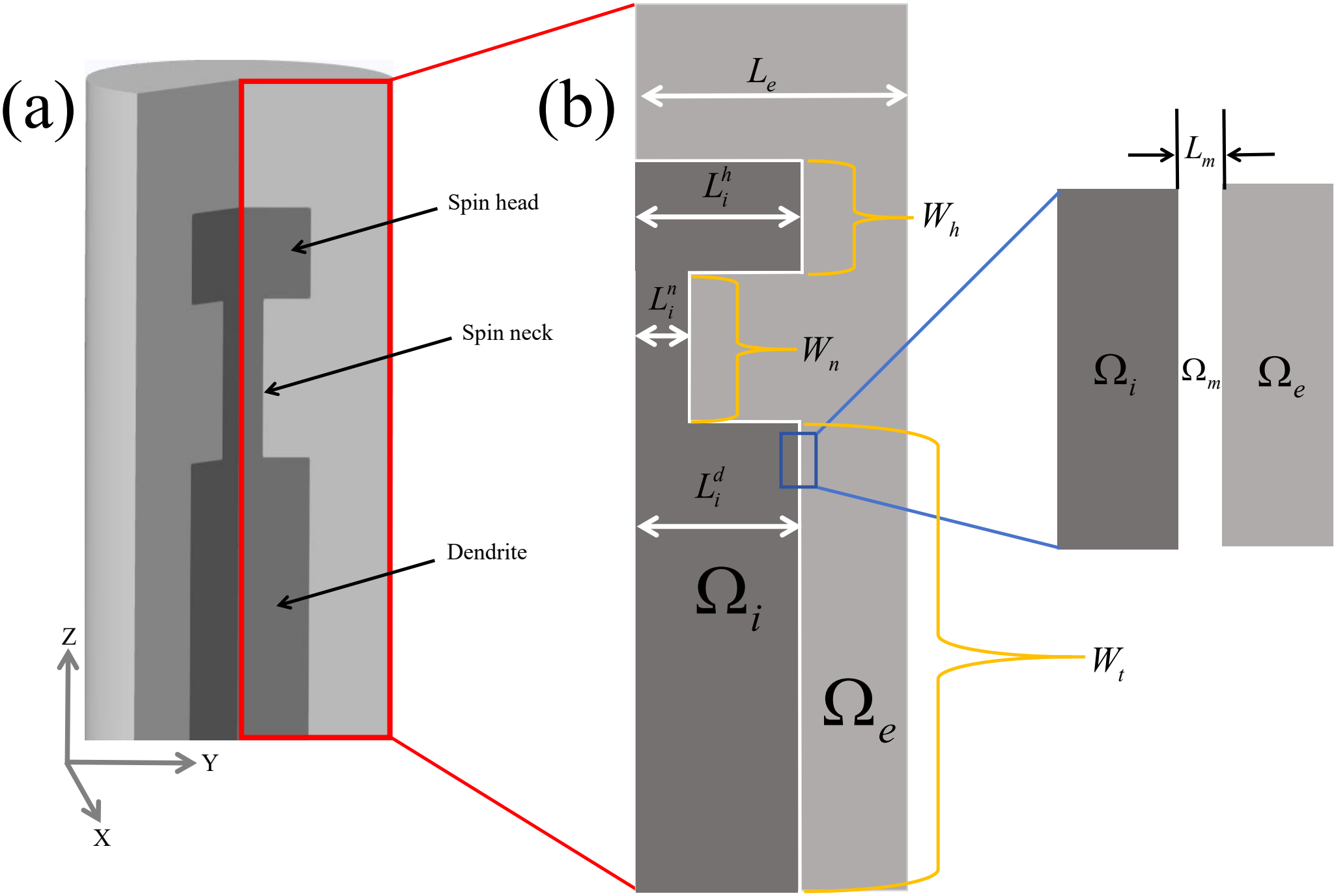
(a) Schematic illustration of the three-dimensional structure of dendrites and extracellular space. (b) Schematic representation of the two-dimensional simulation model. In the figure, *L*_*e*_ represents the radius of the entire cylindrical simulation domain, 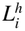 is the radius of the dendritic spine head, 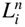 is the radius of the spine neck, 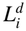 is the radius of the main dendrite trunk. *W*_*h*_ indicates the height of the dendritic head, *W*_*n*_ is the length of the spine neck, and *W*_*t*_ is the length of the main dendrite trunk. Ω_*i*_, Ω_*m*_, and Ω_*e*_ represent intracellular, cell membrane, and extracellular, respectively. The thickness of the cell membrane is *L*_*m*_.

In this paper, the input impedance (*R*_*in*_) of the dendrite can be adjusted by changing its radius. Three dendrite radius parameters are used: 0.5 *µm*, 1.5 *µm*, and 2.5 *µm*. Apart from the dendrite radius, the only parameter yet to be confirmed is the dendrite length. To ensure that the dendrite is long enough so that the open segment of the dendrite can be set as a zero-flux boundary, we examined the effects of different dendrite lengths on potential propagation. The influence and selection of dendrite length on the computational results will be discussed in detail in the following Appendix A. The test results show that the dendritic lengths and radii corresponding to different *R*_*in*_ values are as follows: 1.3 GΩ (*W*_*t*_=1200*µm* and 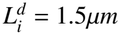), 300 MΩ (*W*_*t*_=1600*µm* and 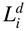 = 1.5*µm*) and 120 MΩ (*W*_*t*_=1600*µm* and 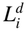 = 2.5*µm*).

The effect of ion diffusion in dendritic spines on current, ion concentration distribution, and electric potential is achieved by introducing an ion pulse at the spine head. This ion pulse region Ω_*s*_ is marked in red in Fig. 2(a). When an increased ion pulse is required, rapid influx or efflux of ions can be accomplished by increasing the ion flux across the cell membrane in the red region. The description of ion pulse stimulation will be detailed in ion transmembrane current later in the article.

**FIG. 2:**
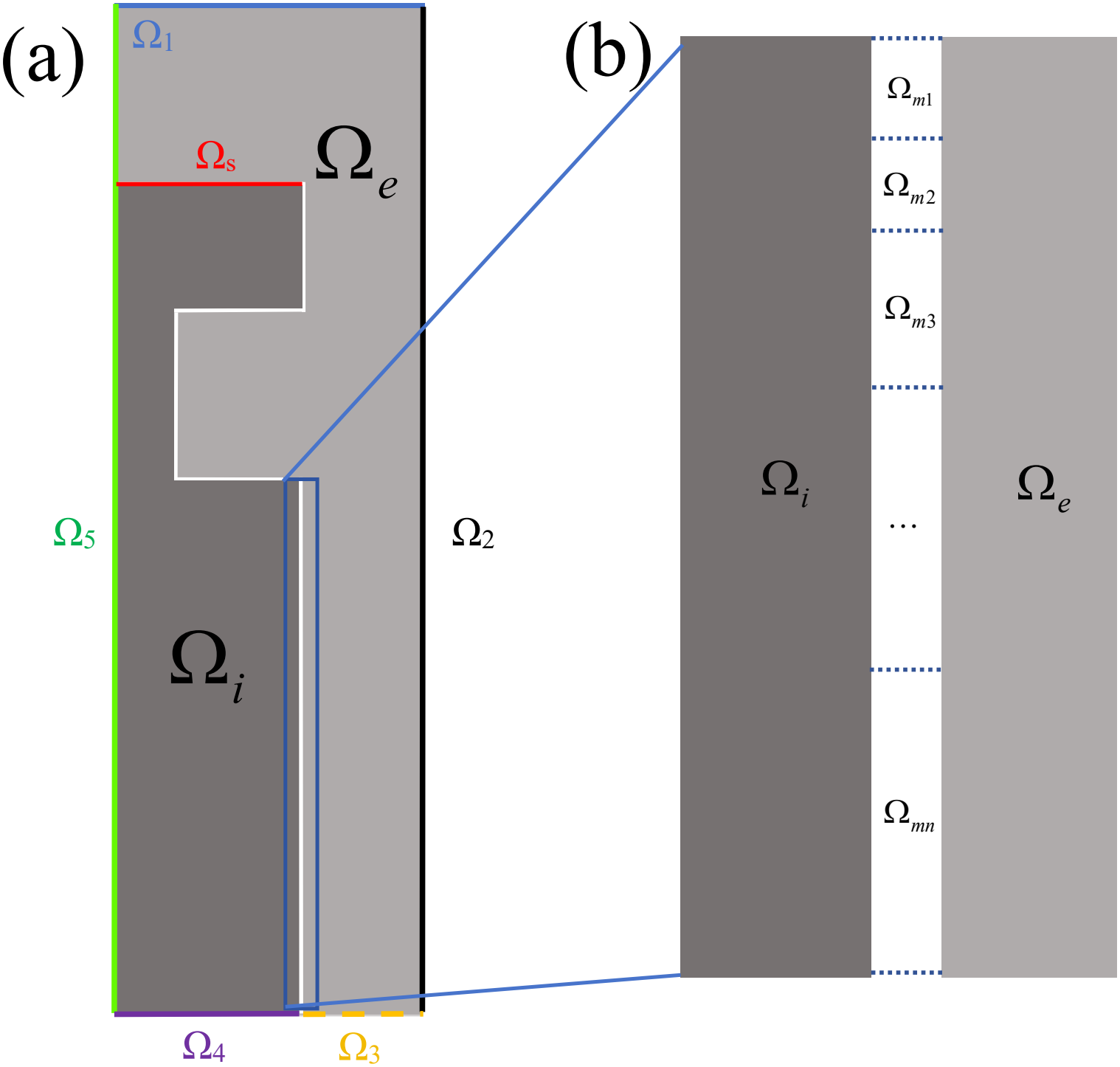
(a) A two-dimensional schematic diagram of dendritic simulation calculation. (b) A segmented representation of the cell membrane, divided into *n* segments of varying lengths—from the point where dendritic spines connect to the dendrite to the terminal end of the dendrite—labeled as Ω_*m*1_, Ω_*m*2_, Ω_*m*3_, …, Ω_*mn*_.

### Ion transmembrane current

To simulate the ion exchange process between intracellular and extracellular environments, this study primarily considers passive sodium and potassium ion channels. Simulating dendrites with the actual size of ion channels would require enormous computational resources and would be difficult to achieve, especially when modeling a large number of ion channels at the nanoscale. The ionic flux across a dendritic membrane is primarily determined by two factors: 1) the intrinsic properties of the cell membrane (the number of ion channels on the membrane), and 2) environmental conditions (ion concentrations and electrical potential across the membrane). In the calculations presented here, we assume that the number of ion channels is independent of their position, so the quantity of a particular ion channel can be expressed in terms of membrane area. The larger the area, the greater the corresponding number of that ion channel. Thus, the flux of the K_*th*_ ion (I_*k*_) across a cell membrane at a given location is determined by the ion concentrations and electrical potential on either side of that membrane. By dividing the cell membrane into different segments, as shown in Fig. 2(b). The ion flux across each segment is determined by the ion concentrations and electric potential on either side of the cell membrane at that location. If the cell membrane is divided into sufficiently small segments, the ion flux at each location can be calculated. However, in practice, there is no need to divide the membrane into extremely small segments, because at positions far from the stimulation site, the gradients of ion concentration and electric potential are relatively small, allowing for an appropriate increase in the length of the membrane segment. As shown in Figure 2, the truncated segmentation of the cell membrane is shorter in the stimulated region, and the length of truncation increases with distance from the stimulation site. In the calculations presented here, regions within 20 *µ*m of the sodium ion stimulation site were divided into equally spaced segments of 0.5 *µ*m in length, while areas beyond 20 *µ*m were divided into segments of 40 *µ*m each. Verification confirmed that further subdivision of these segments would not affect the computational results.

In the calculations of this article, the average ion flux per unit area of potassium and sodium ion channels can be expressed by the model

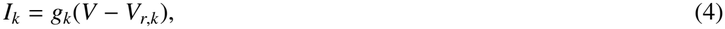

where *g*_*k*_ is the conductance per unit area, which is 0.039 S*/*m^2^ for sodium ions and 0.516 S*/*m^2^ for potassium ions, *V* is the transmembrane potential (in mV), and *V*_*r,k*_ is the Nernst equilibrium potential of the *k*th ion (in mV). The unit area conductance of each ion can be calculated from the resistance of the cell membrane and the resting potential. The equilibrium potential (*V*_*r*_) is assumed to be -70 mV and the membrane resistance per unit area is 18,000 Ω cm^2^.

In addition to passive ion channels on the cell membrane, pulse-stimulated AMPA receptor channels have been added in dendritic spines (the red area in Fig. 2(a)). To simulate the effect of AMPA channel opening following presynaptic glutamate release, we added a controllable membrane conductance mimicking AMPA ion channels in the region of the dendritic spine head. After glutamate is released from the presynaptic terminal and stimulates the postsynaptic membrane, the ionic conductance of AMPA receptor channels increases rapidly, with this conductance being *A*_*k*_ times larger than that of passive ion channels.

The function describing the change in ions flux over time is:

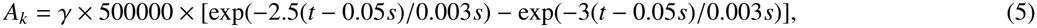

where *t* represents time in seconds. *γ* is a coefficient indicating the difference in conductance changes between sodium and potassium ions; when *γ* is 1, it represents the corresponding sodium ion conductance, and when *γ* is 0.67, it represents the corresponding potassium ion conductance. Using the above equation allows the sodium and potassium ions membrane conductance to exhibit a pulse waveform, and the corresponding sodium and potassium ions current similarly takes on a pulse-like form.

### Initial conditions

At the initial moment, the ion concentrations inside and outside the dendrite are shown in Table 3. Table 3 lists the concentration of four ions—potassium, sodium, calcium, and chloride—inside and outside the cell. The background charge can be calculated using Equation 3 by combining the given concentrations of these four ions with the condition of solution electroneutrality.

**TABLE III:** Initial conditions for intracellular and extracellular ion concentrations.

| Ion | Ω<sub>*e*</sub> | Ω<sub>*i*</sub> |
|---|---|---|
| Na<sup>+</sup> | 150 mmol/L | 15 mmol/L |
| K<sup>+</sup> | 5 mmol/L | 100 mmol/L |
| Ca<sup>2+</sup> | 2 mmol/L | 0.0002 mmol/L |
| Cl<sup>−</sup> | 150 mmol/L | 13 mmol/L |

### Ion concentration boundary

In Fig. 2(a), ion concentration boundary conditions are applied at the boundaries of Ω_1_ and Ω_2_, with the concentrations of various ions equal to those in the extracellular environment. At the open boundaries Ω_3_ and Ω_4_, a no-flux boundary condition was applied. An axisymmetric boundary condition is applied at location Ω_5_.

### Electric boundary

At boundary Ω_1_ and Ω_2_, the potential boundary is set to zero potential. At the open boundaries Ω_3_ and Ω_4_, a no-flux boundary condition was applied. An axisymmetric boundary condition is applied at location Ω_5_.

## Results

To better study the propagation characteristics of current in dendrite spins, we first examined in Figure 3 the evolution of ion concentration and electric potential within the dendritic spin structure from initial conditions to the resting state. As shown in Figure 3(a), at the initial moment, the entire system has zero potential. Over time, the ion concentrations on both sides of the cell membrane change. Ions flow outward under the combined driving forces of electric potential and ion concentration gradients. This change in ion concentration is primarily confined to a region approximately 1-2 nm thick around the cell membrane [13].

**FIG. 3:**
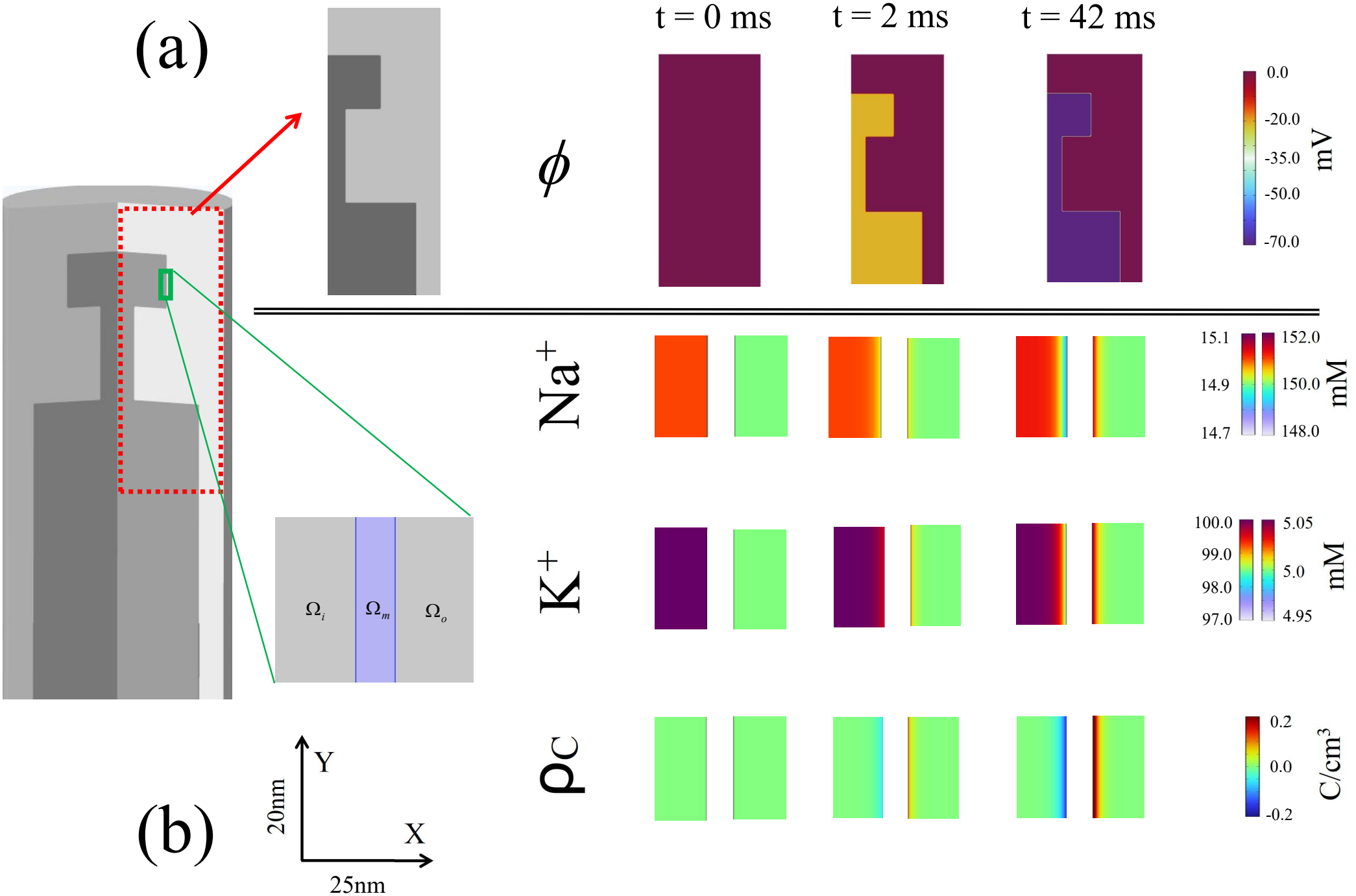
Evolution of intracellular and extracellular ion concentrations and electric potential in the dendrite over time at *R*_*in*_ = 1.3 GΩ. (a) Evolution of potential in dendritic spines and dendrites from the initial state to the resting state. (b) Time evolution of sodium and potassium ion concentrations and charge density across the cell membrane at the spine head, with the same time range as in Fig.3 (a).

After about 40 ms, the ion and charge concentrations across the cell membrane reach stability. In Figure 3(a), the electric potential across the membrane also stabilizes at -70 mV. This indicates that the system has reached the resting membrane potential, and a distinct electrical double layer has formed on both sides of the cell membrane. We examined the resting state results for different dendritic lengths and truncation lengths, and found that these parameters had no effect on the attainment of the resting state.

After the system reaches a resting state, we increase the sodium and potassium ions flux across the cell membrane in region Ω_*s*_ of Fig. 2(a) to simulate sodium and potassium ions injection. The ions injection function is:

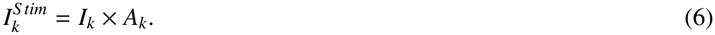

*I*_*k*_ is the passive potassium and sodium ion current, and *A*_*k*_ is the amplification factor. When AMPA receptors are activated, the local sodium and potassium ion current 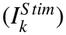 increases by a factor of *A*_*k*_.

In many studies, dendritic spines and dendrites are typically described using electrical components. Neuronal cell solutions are typical electrolytic solutions, and the composition of current in electrolytic solutions differs significantly from that in conductors. In conductors, current is primarily caused by the migration of electrons. Since there is no concentration gradient resulting from ion accumulation, the current due to concentration diffusion does not need to be considered. In charged solutions, however, the total current (*I*_*tot*_) consists of two components: migration current (*I*_migr_) and diffusion current (*I*_diff_), expressed as

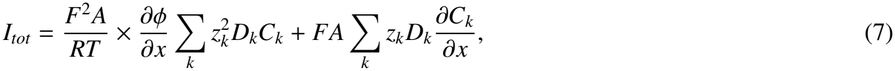

where A is the cross-sectional area of the geometric channel through which the ions flow, R is the universal gas constant, and T is the temperature in kelvins. In Eq. 7, the first term on the right-hand side is the migration term, and the second term is the diffusion term. Next, we will examine in detail the effects of ion diffusion on dendritic spine currents and potentials.

Figure 4 shows the changes in different ion concentrations within dendritic spines under pulse stimulation. After the injection of a sodium ion pulse, the concentration of sodium ions in the dendritic spine head begins to rise rapidly, increasing by approximately 10 mmol*/L* in approximately 5 ms, as shown in Fig. 4(a). As the sodium ion concentration increases, the potassium ion concentration starts to decrease, while the chloride ion concentration rises accordingly. During this process, the potassium ion concentration in the dendritic spines is lower than that in the dendrites, and the potassium ion concentration at the head of the spine decreases by approximately 9 mmol*/L*. This indicates that ion diffusion plays a deep role in the electrical signal transmission following stimulation of dendritic spines, rather than merely through migration current.

**FIG. 4:**
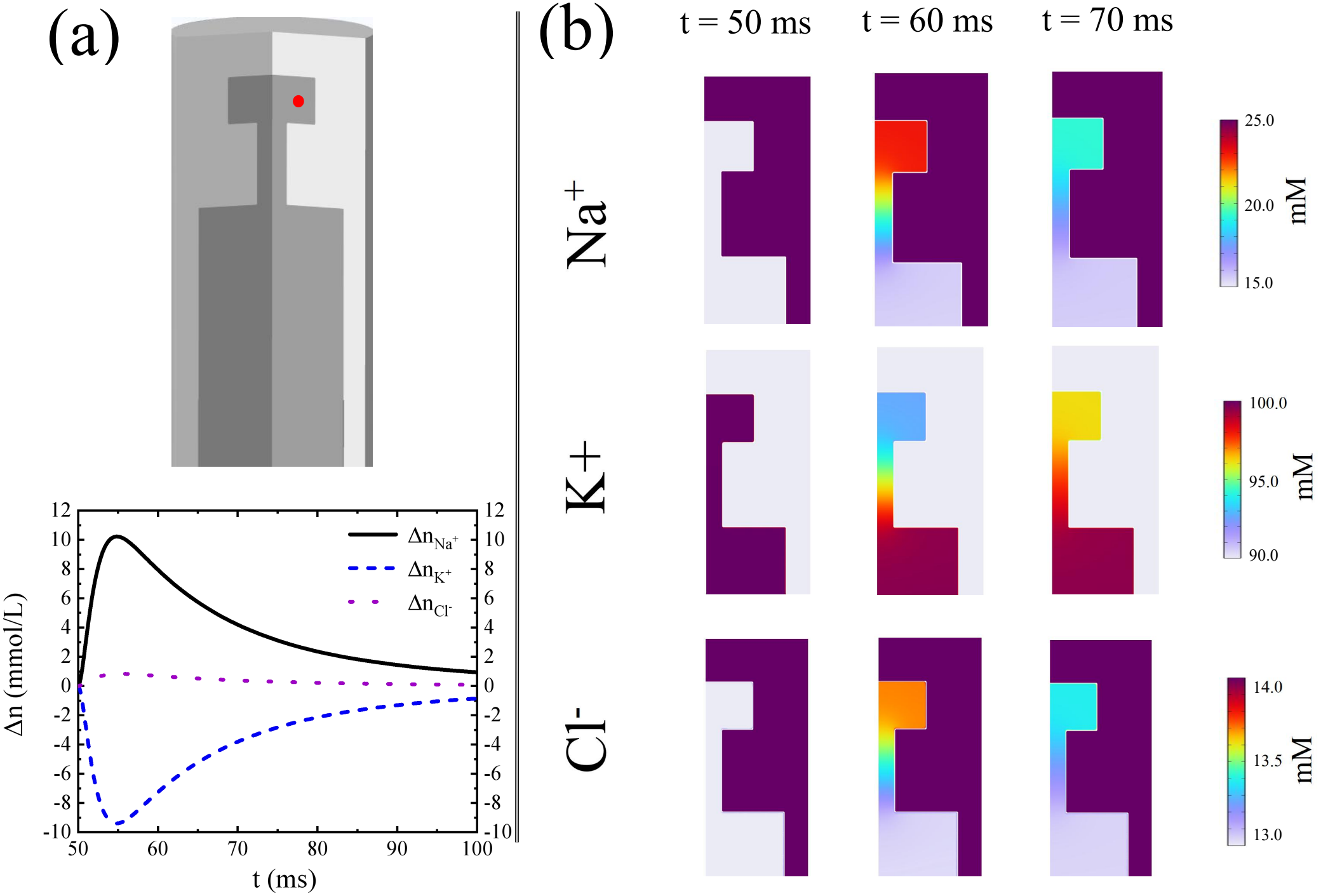
(a) Relative concentration (△n) changes of sodium, potassium, and chloride ions (at the red measurement point) in dendritic spines. △n is the difference of the instantaneous ion concentration to its resting state concentration. (b) Ion concentration change heat map in dendritic spines. The *R*_*in*_ is 1.3GΩ.

To better examine the effect of ion diffusion on the current, we examine in detail the distribution of dendritic spin current in Fig. 5. We divide the *I*_tot_ flowing out of the dendritic spine into *I*_migr_ and *I*_diff_,

**FIG. 5:**
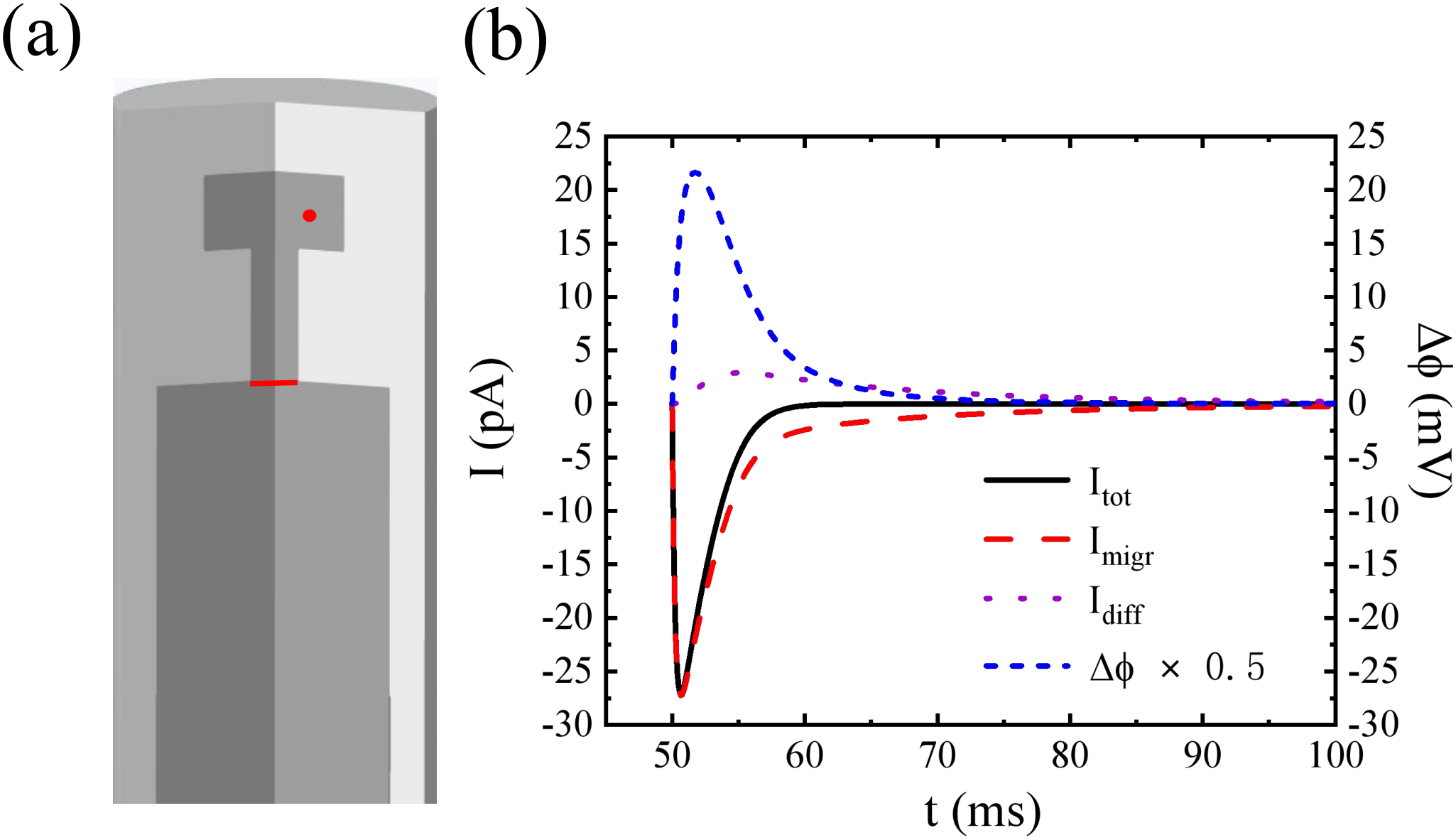
(a) Schematic illustration of the boundary for calculating various currents on a dendritic spine. The red boundary is used to compute I_tot_, I_diff_ and I_migr_ exiting the spine. The position of the red dot is used to calculate the potential (*V*) at the dendritic spine head. Δ*ϕ* represents the depolarizing potential difference (*V* - *V*_*r*_) at the corresponding position. (b) The evolution of I_tot_, I_diff_ and I_migr_ over time. The sign of the current indicates whether it flows into or out of the dendritic spine. A negative value indicates outward flow, while a positive value indicates inward flow. The *R*_*in*_ is 1.3GΩ.

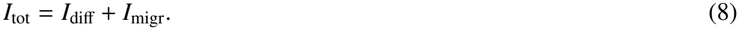

As shown in the figure 5(b), when stimulating current (the stimulating current begins to be injected at 50 ms, as shown in Equation 6.) flows into the dendritic spine, the current flowing out through the spine neck into the dendrite also increases. Since the response speed of the electric field is much faster than that of ion concentration changes, during the early stage of current injection (within approximately 1 ms), the migration current carries the entire transport process of the stimulus current. As time increases, various ion concentration gradients continue to build up, and diffusion current begins to contribute significantly. About 5 ms after the onset of stimulation, the diffusion current reaches its peak, with a magnitude of approximately 2.5 pA.

More importantly, the diffusion current flows into the dendritic spine from the dendrite, effectively charging the spine. During the entire dendritic spine depolarization process, the charge contributed by *I*_diff_ to the dendritic spine is approximately 60% of the total charge contributed by *I*_tot_. Due to this factor, 1 ms after the onset of sodium ion current, the *I*_migr_ exceeds the *I*_tot_ flowing out the dendritic spine. Compared to the cable model, the diffusion current increases the depolarization potential of the dendritic spine. Similar results have also been confirmed in a one-dimensional diffusion model [9]. Another interesting finding is that the accumulation of ion concentration prolongs the duration of depolarization in the dendritic spine. As shown in Fig. 5(b), the *I*_tot_ reaches zero at 60 ms; according to Ohm’s law (neglecting the diffusion current), there should be no potential difference at this moment. However, in reality, the spine remains depolarized for approximately an additional 10 ms. This effect of the diffusion current facilitates the summation of presynaptic signals with postsynaptic action potentials to some extent, thereby promoting synaptic potentiation. For Hebbian plasticity rules, diffusive currents may play an important role by providing a wider time window for spike-timing-dependent plasticity (STDP).

To better understand how diffusion current affects ion diffusion and membrane potential in dendritic spines under different *R*_*in*_, we compared the changes in diffusion current and membrane potential at different *R*_*in*_ in Figure 6. In Figure 6, the *R*_*in*_ are 1.3 GΩ, 300 MΩ, and 159 MΩ, respectively. Changes in *R*_*in*_ directly affect the contribution of diffusion current to the membrane potential and charge in the dendritic spine head. Under the same AMPA channel open conditions (Equation 4), the total current flowing through the dendritic spine increases as *R*_*in*_ decreases (Fig. 6(b)), whereas the change in depolarizing potential does the opposite (Fig. 6(a)). This is mainly because, as *R*_*in*_ decreases, it becomes difficult for charges to accumulate in the dendritic spines.

**FIG. 6:**
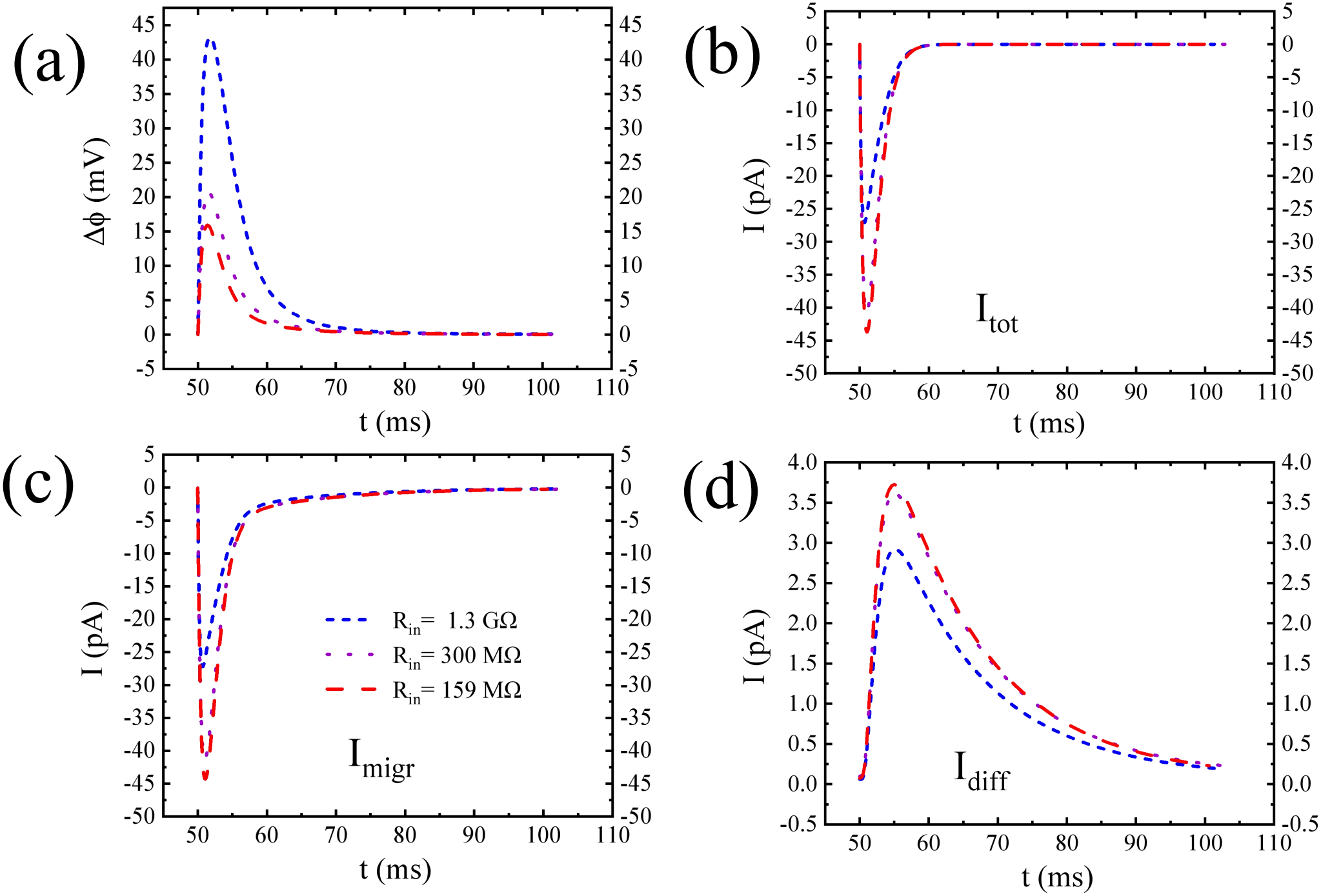
The time-dependent changes in *ϕ* (a), *I*_tot_ (b), *I*_migr_ (c) and *I*_diff_ (d), under different input impedances. The data extraction locations in Fig. 6 are the same as those for the corresponding data in Fig. 5.

For terminal dendrites with an input impedance of 1.3 GΩ, the effect of the diffusive current is more pronounced, significantly elevating and prolonging the depolarizing potential.

As *R*_*in*_ decreases, *I*_migr_ increases rapidly, while *I*_diff_ changes relatively little. When *R*_*in*_ decreases from 1.3 GΩ to 159 MΩ, the peak of *I*_diff_ increases from 2.6 pA to 3.7 pA, while the peak of *I*_migr_ increases from -25 pA to -45 pA. Regardless of *R*_*in*_ , *I*_diff_ plays a role in charging the dendritic spine, thereby increasing both the magnitude and duration of the depolarizing potential of the dendritic spine.

Therefore, when the dendritic radius is small, the effect of diffusion current is large; as the dendritic radius increases, the effect of diffusion current begins to weaken. For the same dendritic spine size and AMPA channel opening conditions, the electrical signal response of dendritic spines varies at different dendritic diameters. This may also be a source of differences in synaptic plasticity. In many existing studies on the electrical isolation properties of dendritic spines, the effect of ion concentration diffusion on current is usually neglected. Therefore, when studying electrical signals in dendritic spines, the effect of ion diffusion must be taken seriously.

## Conclusion

This study uses the Nernst–Planck–Poisson equations at the nanoscale to investigate the effects of ion diffusion on ion concentration and current distribution within dendritic spines. The results show that when dendritic spines are stimulated by ionic currents, diffusive currents play an important role in charge transfer within the spines. When a dendritic spine reaches a depolarized state, diffusive currents flow from the dendrite into the spine. These diffusive currents charge the spine, thereby prolonging its depolarization duration. The prolonged depolarization time facilitates the summation of presynaptic action potentials with the reverse potential of postsynaptic neurons, thereby enhancing synaptic plasticity. In addition, we found that the effect of diffusive currents is related to the input impedance of the dendrite. When the input impedance of the dendrite connected to the spine is high, the effect of diffusive currents is stronger; as the input impedance of the dendrite decreases, the effect of diffusive currents also diminishes. Therefore, when studying the electrical properties of dendritic spines, the influence of diffusive currents should not be overlooked, especially in the terminal regions of dendrites.

## Appendix A

Figures 7 and 8 examine the effect of boundary conditions at the open end of the dendrite on potential propagation under different input impedances. The figures show the potential changes (Δ*L*) at the dendritic spine head and at distances of 100, 500, 1200 and 1600 *µ*m from the stimulation site at the spine head. As predicted by the cable model, the higher the axial resistance, the faster the potential decays. Therefore, the length of the dendrite should decrease as the input impedance increases. In Figure 7, the input impedance is 1.2 GΩ, and it can be seen that the potential in the open segment (Δ*L* = 1200 *µ*m) of the dendrite remains almost unchanged throughout the depolarization process. Similar results are also confirmed in Figure 8, where the input impedance used is 159 MΩ. Therefore, when the input impedance is 1.2 GΩ, the dendritic length is 1200 *µ*m; when the input impedance is 159 MΩ or 300 MΩ, the dendritic length is 1600 *µ*m.

**FIG. 7:**
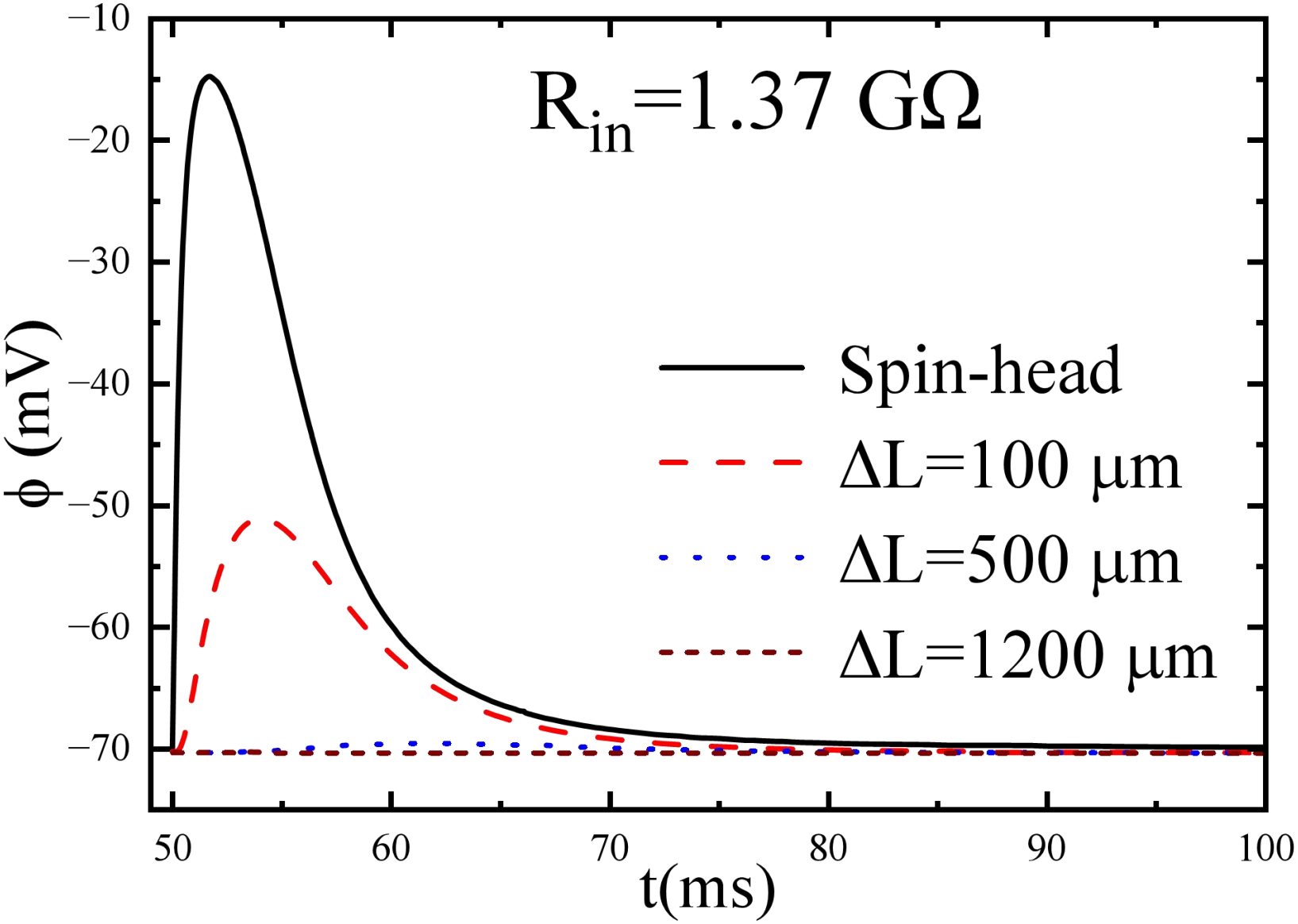
Temporal variation of electric potential at different positions along a 1200-*µ*m-long dendrite, relative to the stimulation site.

**FIG. 8:**
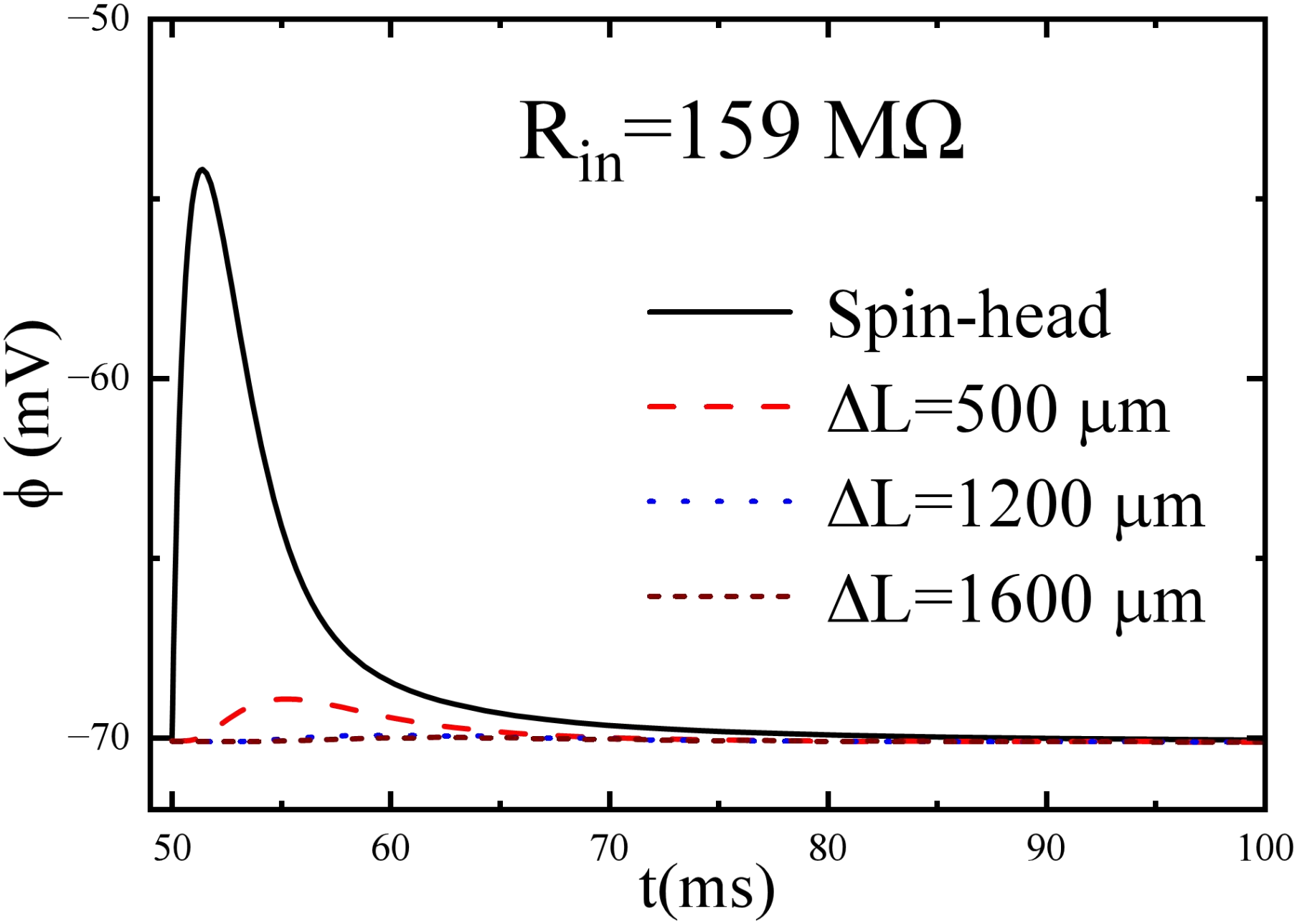
Temporal variation of electric potential at different positions along a 1600-*µ*m-long dendrite, relative to the stimulation site.

